# The O-antigen of lipopolysaccharide enhances Coxsackievirus B3 binding interactions with *Salmonella enterica*

**DOI:** 10.64898/2026.12.15.774303

**Authors:** Rachel P. Tat, Alexander L. Champa, Basel H. Abuaita, Christopher M. Robinson

**Affiliations:** Department of Microbiology and Immunology, Indiana University School of Medicine, Indianapolis, IN, USA; Department of Pathobiological Sciences, Louisiana State University School of Veterinary Medicine, Baton Rouge, LA, USA

## Abstract

Enteric viruses are major pathogens transmitted through the fecal-oral route that infect the gastrointestinal tract and cause significant disease. A growing body of evidence indicates that intestinal bacteria can promote the replication and pathogenesis of several enteric viruses, including poliovirus, reovirus, norovirus, and Coxsackievirus. Specifically, these viruses can bind directly to bacteria, and bacterial cell wall components can enhance viral stability and infectivity. However, bacterial cell wall determinants that mediate these interactions remain poorly defined. Here, we used Coxsackievirus B3 (CVB3) and *Salmonella enterica* serovar Enteritidis (SE) to characterize viral-bacterial binding interactions. We found that CVB3 binds to isolated SE lipopolysaccharide (LPS). This binding interaction was dependent on specific LPS structures, as CVB3 did not bind to rough-type SE LPS or LPS from *Escherichia coli.* These findings are consistent with our previous observation that LPS from *Salmonella enterica* enhances CVB3 stability, whereas LPS from *Escherichia coli* does not. Using an SE mutant with a truncated O-antigen, we found that O-antigen promotes CVB3 binding to whole SE. Finally, we found that binding to O-antigen-bearing SE has functional consequences for viral infection, enhancing CVB3 infectivity and reducing viral decay. Together, these data specifically identify the SE O-antigen as an important determinant of CVB3 binding and demonstrate that this interaction is associated with increased viral infectivity and stability. Our results provide mechanistic insight into how specific bacterial surface structures influence enteric viral biology.

**IMPORTANCE:** Intestinal bacteria can enhance enteric viral replication, infection, and stability. However, the mechanisms underlying direct interactions between enteric viruses and bacteria remain poorly understood. Furthermore, it is unclear whether these direct binding interactions contribute to bacteria-mediated enhancement of viral pathogenesis. Here, we demonstrate that a specific bacterial cell wall component influences the binding interaction between Coxsackievirus B3 (CVB3) and *Salmonella enterica* serovar Enteritidis. We found that viral binding correlates with bacteria-mediated enhancement of CVB3 infectivity and stability. Collectively, these data provide new insight into the direct interactions between CVB3 and bacteria and their role in modulating viral infection.

## INTRODUCTION

Enteric viruses are significant human pathogens transmitted by the fecal-oral route that infect the gastrointestinal (GI) tract. These viruses are highly transmissible, spread through person-to-person contact and through contaminated food and water sources (1). Many enteric viruses cause acute gastroenteritis, which is associated with vomiting, diarrhea, and fluid loss. Consequently, along with bacterial infections, enteric viruses contribute to diarrheal disease, a leading cause of mortality and malnutrition in children under 5 years of age (2, 3). Importantly, enteric viruses are not limited to the gastrointestinal tract, as these viruses can disseminate and cause disease in other organs (3, 4). Among enteric viruses, Coxsackieviruses are widespread and associated with a range of diseases including hand, foot, and mouth disease, acute gastroenteritis, generalized myositis, and myocarditis (5). Specifically, group B Coxsackieviruses are associated with severe myocarditis in neonates and Coxsackievirus B3 (CVB3) is a commonly identified cause of myocarditis, which can lead to sudden cardiovascular deaths (6-8). Despite the prevalence and severity of CVB3 infections, no approved vaccines or treatments are currently available.

As enteric viruses traverse the GI tract to initiate infection, these viruses encounter a diverse population of gut bacteria (9). Approximately 10^14^ bacteria colonize the GI tract, with molecular sequencing approaches suggesting the presence of more than 3,000 bacterial species (10, 11). This close proximity provides opportunities for interactions between enteric viruses and gut bacteria. Previous studies have established a new paradigm where gut bacteria can promote the replication, pathogenesis, and transmission of several enteric viruses, including CVB3 (12-15). These effects are dependent on specific bacterial species, bacterial cell wall components, and other bacterial factors that enhance viral infection and stability, which vary among enteric viruses (14-18). Despite these findings, the mechanisms underlying bacteria-mediated enhancement of enteric viral infection remain unclear. Therefore, defining the direct interactions between enteric viruses and bacteria is important for understanding how the intestinal environment influences viral infection and pathogenesis.

Multiple enteric viruses are known to bind to bacteria. There is evidence showing that reovirus, poliovirus, murine norovirus, and human norovirus are able to bind to various bacterial species (17, 19-22). These interactions are diverse, and different enteric viruses have different bacterial requirements for enhancement of infectivity (15). Furthermore, viruses are known to bind to bacterial cell wall components. Poliovirus and mouse mammary tumor virus are able to bind to bacterial lipopolysaccharide (LPS) (12, 13, 16). Additionally, human norovirus is known to bind to human blood group antigens (HBGAs), which can be expressed by bacteria (14, 23). Although viral binding to bacterial cell wall structures have been studied, the specific components of these structures that are required for binding have not been well defined. Because viral interactions with bacteria differ among even related enteric viruses, it is important to define the specific components that drive each of these interactions. For example, both *Escherichia coli* and *Salmonella enterica* are able to enhance poliovirus infectivity, but only *S. enterica* enhances CVB3 infectivity (18). The specific bacterial factors that mediate these different interactions and the extent to which viral-bacterial binding contributes to bacteria-mediated enhancement viral infection remain unclear.

Here, using CVB3 and *Salmonella enterica* serovar Enteritidis (SE) as our model virus-bacterium pair, we demonstrate that lipopolysaccharide (LPS), a major component of the Gram-negative bacterial cell wall, influences CVB3 binding to *Salmonella*. Furthermore, CVB3 binding to SE correlates with bacteria-mediated enhancement of viral infectivity and stability. Together, these data indicate that specific bacterial cell wall components influence direct interactions between CVB3 and SE and suggest that these interactions contribute to bacteria-mediated enhancement of CVB3 infection. Understanding the mechanisms underlying these interactions provides insight into how gut bacteria influence enteric virus pathogenesis and transmission.

## RESULTS

### CVB3 binds to isolated LPS from *Salmonella enterica* serovar Enteritidis and is dependent on the oligosaccharide structure of LPS

Our previous work demonstrated that LPS from *Salmonella enterica* serovar Enteritidis (SE), but not *E. coli*, enhances the stability and infectivity of CVB3 (18). However, whether CVB3 directly binds to isolated LPS from *Salmonella enterica* remains unknown. To assess CVB3 binding to SE LPS, we utilized biotinylated LPS and a monomeric avidin column. Briefly, 10^8^ plaque-forming units (PFU) of CVB3 was incubated with increasing amounts of the biotinylated SE LPS, and LPS-associated CVB3 was quantified in the eluted fractions by standard plaque assay. Incubation of CVB3 with biotinylated LPS produced a modest peak of infectious virus in the eluted fractions, which increased when CVB3 was incubated with a higher concentration of biotinylated LPS (Fig. 1A). In contrast, no peaks were detected when CVB3 was incubated with PBS or biotin alone, indicating minimal nonspecific binding to the avidin column or to the biotin moiety of the biotinylated LPS, respectively (Fig. 1A). These data suggest that CVB3 directly binds to LPS from SE in a concentration-dependent manner.

**Figure 1:**
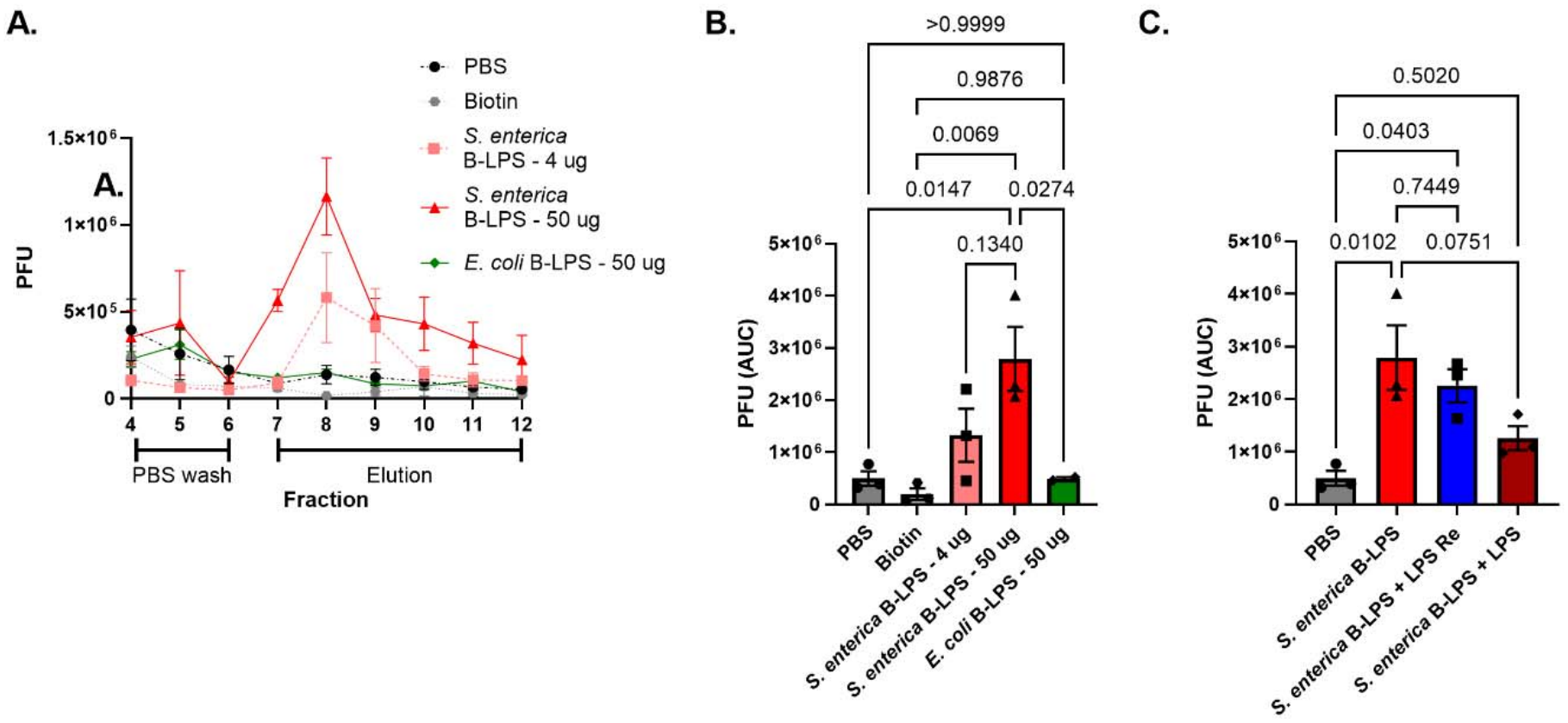
CVB3 binds to S. enterica Enteritidis LPS. (A) CVB3 (10^8^ PFU) was incubated with biotinylated *S. enterica* Enteritidis LPS or *E. coli* O111:B4 LPS. PBS and biotin were included as controls. Samples were applied to a monomeric avidin column and washed with PBS to collect unbound CVB3. LPS-bound CVB3 was eluted with excess biotin, and the amount of infectious virus in each fraction was quantified by plaque assay. (B) Total bound CVB3 was quantified by calculating the area under the curve (AUC) of the eluted fractions. (C) CVB3 was incubated with biotinylated *S. enterica* Enteritidis LPS in the presence of equal amounts of unlabeled smooth-type or rough-type LPS as competitors. Bound CVB3 was collected and quantified as described in (A). Data represent 2-3 independent experiments. Error bars represent ± SEM and *P*-values were calculated using one-way ANOVA with Tukey’s multiple comparisons test.

We next investigated whether CVB3 could similarly bind to LPS isolated from *E. coli*. CVB3 (10^8^ PFU) was incubated with a high concentration of biotinylated *E. coli* LPS, and binding was assessed using the same monomeric avidin column approach. Unlike SE LPS, *E. coli* LPS did not produce a detectable peak of infectious CVB3 in the eluted fractions. (Fig. 1A). To quantify these differences, we determined total LPS-associated CVB3 by calculating the area under the curve (AUC) of the eluted fractions. Incubation with a high concentration of biotinylated SE LPS resulted in significantly more infectious CVB3 in the eluted fractions compared with PBS and biotin controls, as well as biotinylated *E. coli* LPS (Fig. 1B). Collectively, these data suggest that CVB3 associates with isolated LPS from SE, whereas binding to *E. coli* LPS was not detected. The results are consistent with our previous findings demonstrating that *S. enterica* LPS, but not *E. coli* LPS, enhances CVB3 thermal stability (18).

LPS comprises a lipid A, a core oligosaccharide structure, and a variable O-antigen chain. Since our previous work found that LPS-mediated stability of CVB3 was independent of the lipid A (18), we hypothesized that the O-antigen or core oligosaccharide structures were likely to be important for binding to CVB3. To test this hypothesis, we assessed whether unlabeled rough *S. enterica* LPS, which lacks the core oligosaccharide and O-antigen, can compete with full-length biotinylated *S. enterica* LPS for binding to CVB3. Addition of equal amounts of unlabeled rough-type LPS did not significantly reduce binding of CVB3 to biotinylated full-length LPS and the amount of bound CVB3 was still significantly greater compared to the PBS control (Fig. 1C). In contrast, the addition of unlabeled full-length LPS reduced CVB3 binding to biotinylated full-length LPS and recovery was not significantly greater than with the PBS control, demonstrating that full-length LPS is required for CVB3 binding (Fig. 1C). Together, these data suggest that direct interactions between CVB3 and SE LPS require the O-antigen and/or the core oligosaccharide components of LPS.

### The LPS O-antigen of SE is required for binding CVB3

Our laboratory previously demonstrated that CVB3 associates with SE, suggesting that CVB3 can interact directly with bacterial cells (18). Therefore, we sought to characterize the interaction between CVB3 and SE. CVB3 (10^5^ PFU) was incubated with different amount of SE (10^7^, 10^8^, or 10^9^ colony-forming units; CFU) for 1 hour at 37°C to assess for CVB3 adherence to SE. Inert beads with a similar diameter to SE were included as a control for nonspecific binding of CVB3. Following incubation, bacteria and beads were pelleted and washed with phosphate-buffered saline (PBS).CVB3 bound to the pellet was quantified by standard viral plaque assay. We recovered significantly more CVB3 from bacterial pellets than from the bead control (Fig. 2A). Additionally, SE-associated CVB3 increased with increasing bacterial concentration, demonstrating a dose-dependent interaction (Fig. 2A). To directly visualize the interaction between CVB3 and SE, purified CVB3 was incubated with SE for 1 hour at 37°C and imaged by electron microscopy. Following incubation, bacteria were pelleted, washed with PBS, and analyzed by negative-stain electron microscopy. Imaging revealed multiple CVB3 virions associated with the surface of SE cells (Fig. 2B), providing visual evidence of direct binding interactions between CVB3 and SE. Together, these data demonstrate that CVB3 binds directly to SE.

**Figure 2:**
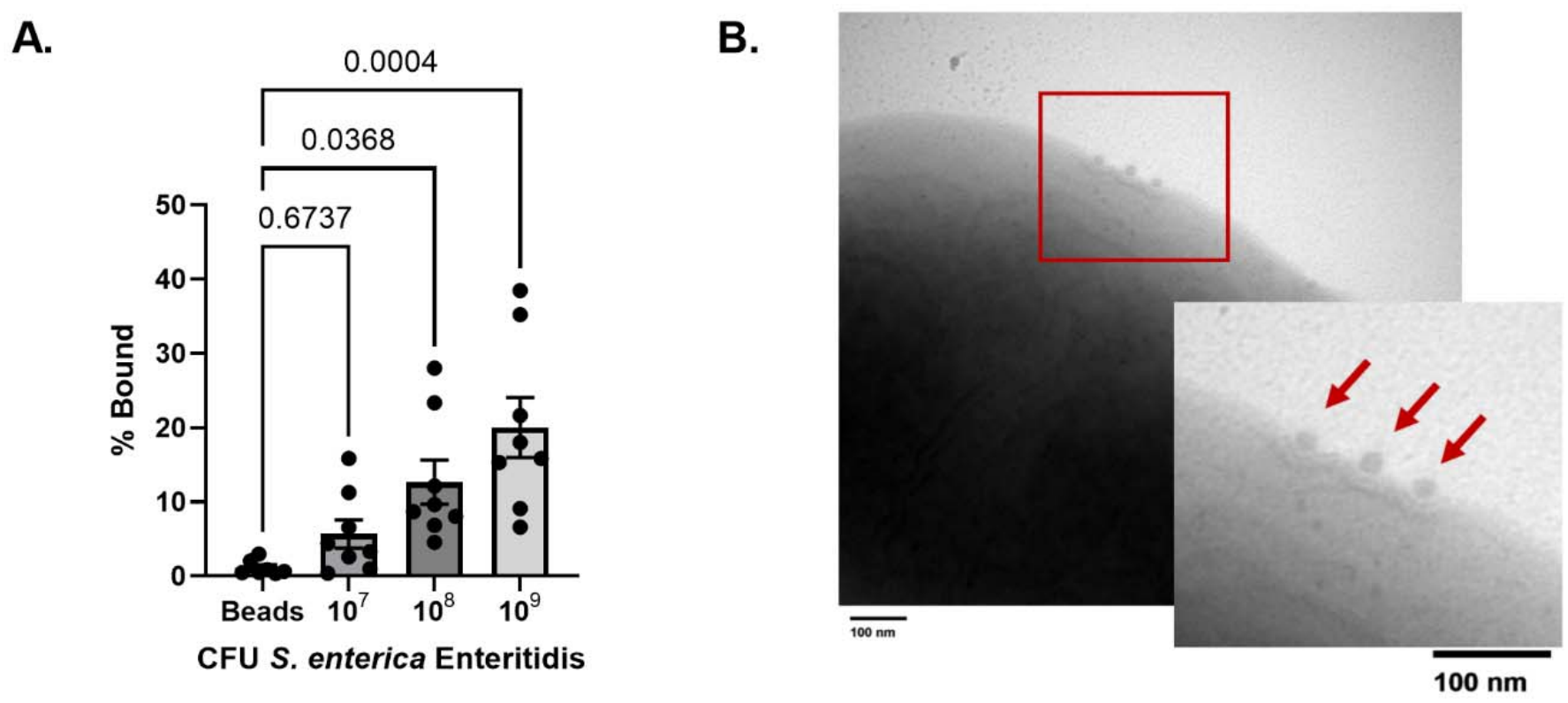
CVB3 binds to whole *Salmonella enterica* serotype Enteritidis bacteria. (A) CVB3 (10^5^ PFU) was incubated with increasing amounts of *Salmonella enterica* serotype Enteritidis (SE). After incubation, bacteria were pelleted and washed to remove unbound virus. Bacteria-bound CVB3 was quantified via a standard plaque assay. Data represent 4 independent experiments with technical duplicates. Error bars represent ± SEM, and *P*-values were calculated using one-way ANOVA with Tukey’s multiple comparisons test. (B). Purified CVB3 (10^7^ PFU) was incubated with 10^9^ CFU of SE, and CVB3 virions bound to the bacterial surface of SE were visualized by negative-stain electron microscopy.

We next investigated whether specific surface components of SE played a role in this binding interaction with CVB3. Based on previous data, we reasoned that LPS may play a role in CVB3 binding to SE and that the O-antigen may enhance binding interactions. To test the contribution of the O-antigen to CVB3 binding to SE, we used a previously described SE transposon mutant (24). The *rfaL* gene (SE*_rfaL::Tn5_*) is the LPS biosynthesis gene responsible for ligating the O-antigen to the LPS structure (24, 25). Therefore, SE*_rfaL::Tn5_* features a truncated LPS structure that lacks the O-antigen (Fig. 3A). First, we assessed CVB3 binding to wild-type SE and SE*_rfaL::Tn5_* using our bacterial binding assay. CVB3 was incubated with 10^9^ CFU of SE or SE*_rfaL:tn5_*, and associated CVB3 was quantified with a standard plaque assay. We found a significant reduction in CVB3 associated with SE*_rfaL:Tn5_* pellets compared with wild-type SE pellets (Fig. 3B), suggesting that loss of O-antigen reduces CVB3 binding to SE.

**Figure 3:**
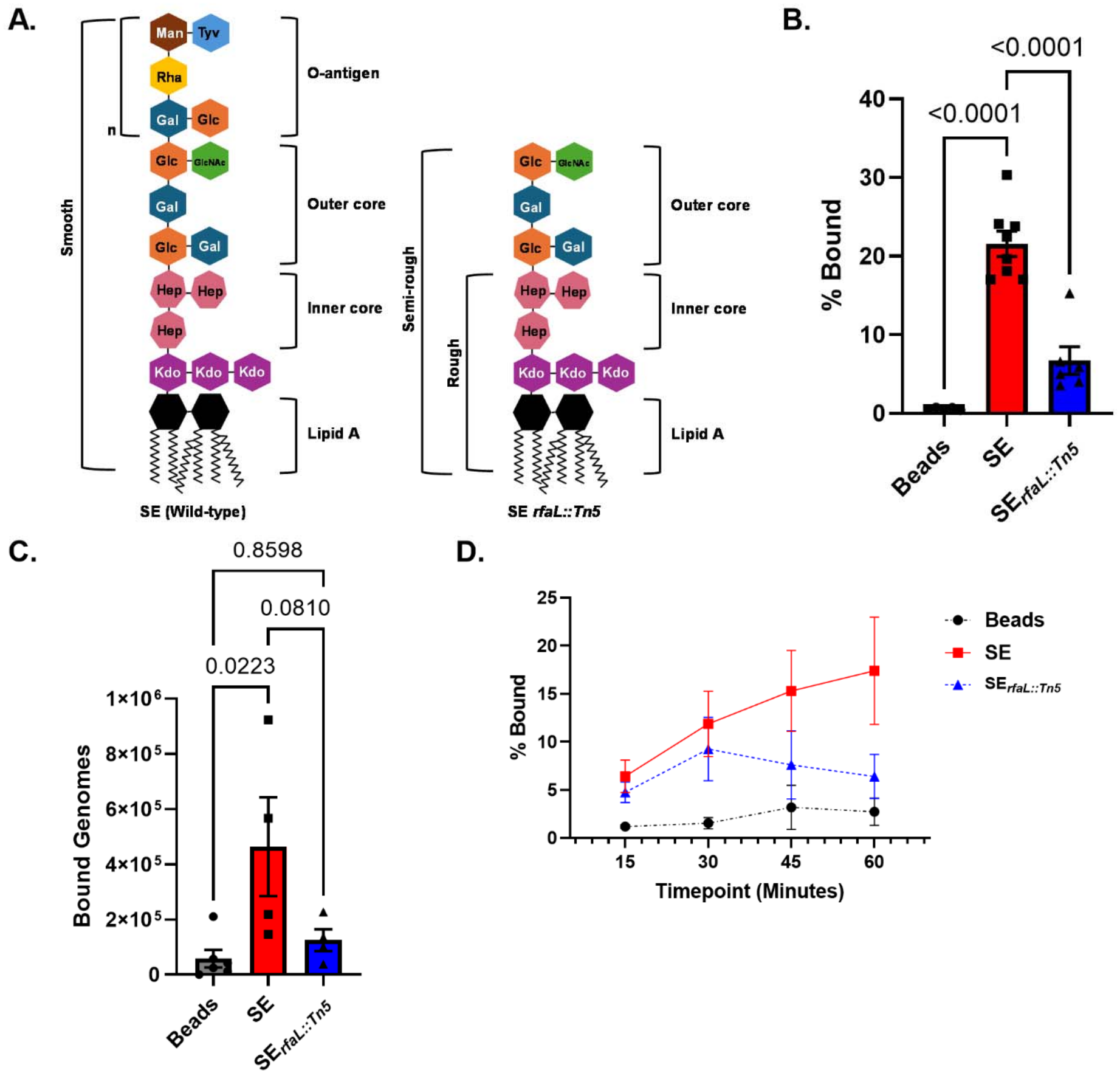
The O-antigen of *S. enterica* Enteritidis enhances CVB3 binding to whole bacteria. (A) Schematic of the basic structure of LPS from SE, highlighting the major components of LPS. Adapted from (24). CVB3 (10^5^ PFU) was incubated with 10^9^ CFU of SE or the O-antigen deficient SE*_rfaL::Tn5_* mutant. (B) Bacteria-bound CVB3 was quantified by plaque assay or (C) by qRT-PCR. (D) The kinetics of CVB3 binding to SE, SE*_rfaL::Tn5_* mutant, or beads (control) were quantified by plaque assay at indicated time points. Data represent n≥4 independent experiments. Error bars represent ± SEM, and *P*-values were calculated using one-way ANOVA with Tukey’s multiple comparisons test.

Because plaque assay measurements depend on viral infectivity and our previous work demonstrated that bacterial interactions could alter CVB3 infectivity (18), we next quantified pellet-associated CVB3 in an infectivity-independent measure of viral binding. We quantified bound CVB3 using quantitative reverse transcription PCR (qRT-PCR) to assess the number of CVB3 genome copies associated with the bacterial pellets. We observed significantly greater bound CVB3 genome copies associated with wild-type SE pellets compared to the bead control (Fig. 3C). Furthermore, fewer CVB3 genome copies were associated with the SE*_rfaL::Tn5_* pellet compared with wild-type SE (Fig. 3C). These findings support our plaque assay results and indicate that reduced recovery of CVB3 associated with the SE*_rfaL::Tn5_* pellet reflects decreased viral binding rather than solely differences due to infectivity.

Finally, we examined whether the loss of the O-antigen altered the kinetics of CVB3 association with SE. Pellet-associated CVB3 was quantified at multiple time points throughout the 1-hour incubation. We found that CVB3 association with SE progressively increased over time, whereas a comparable increase was not observed with SE*_rfaL::Tn5_* (Fig. 3D). Together, these results demonstrate that the loss of O-antigen reduces CVB3 association with SE, supporting the role of O-antigen in promoting CVB3 binding to the surface of SE.

### The O-antigen contributes to SE-mediated enhancement of CVB3 infectivity and stability

Our previous data demonstrated that SE enhances CVB3 infectivity and that smooth-type, but not rough-type, SE LPS enhances CVB3 stability (18). Having established that O-antigen loss reduces CVB3 binding to SE, we next investigated whether the O-antigen contributes to SE’s functional effects on CVB3 infectivity. To evaluate this, we incubated 10^5^ PFU of CVB3 with 10^8^ CFU of SE or SE*_rfal::Tn5_* for 6 hours at 37 °C and assessed recovery of infectious CVB3 by a standard plaque assay after bacterial exposure. Consistent with our previous findings, incubation with wild-type SE enhanced CVB3 infectivity compared with the PBS control (Fig. 4A). Incubation with the SE*_rfaL::Tn5_* mutant also resulted in greater recovery of infectious CVB3 compared to PBS; however, recovery was reduced compared to wild-type SE (Fig. 4A). These findings indicate that although SE lacking the O-antigen retains some capacity to maintain CVB3 infectivity, the O-antigen contributes to the enhanced CVB3 infectivity mediated by wild-type SE.

**Figure 4:**
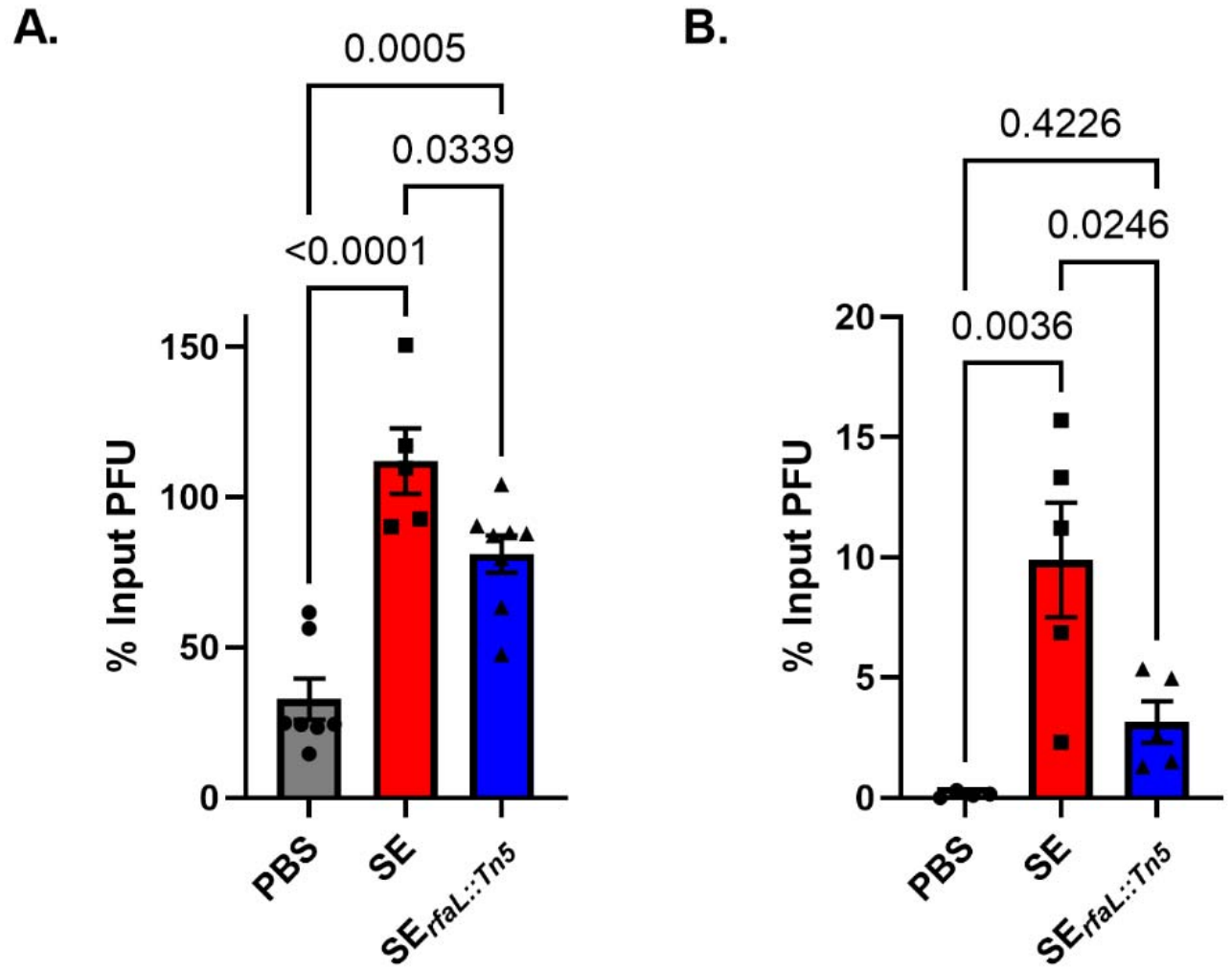
The O-antigen of *S. enterica* Enteritidis influences CVB3 infectivity and stability. CVB3 (10^5^ PFU) was incubated with PBS or 10^8^ CFU of SE or the O-antigen-deficient SE*_rfaL::Tn5_* mutant at 37°C for (A) 6 hours or (B) 72 hours. For each time point, infectious CVB3 was quantified by standard plaque assay. Data represent 3-4 independent experiments with technical replicates. Error bars represent ± SEM, and *P*-values were calculated using one-way ANOVA with multiple comparisons.

Several studies have shown that bacteria can stabilize enteric viruses over an extended period of time (12, 16-18, 21, 22), and that SE is able to reduce the rate of decay of CVB3 (18). Therefore, we next investigated whether the O-antigen contributes to SE-mediated stabilization of CVB3 over an extended incubation period to assess CVB3 stability. We incubated 10^5^ PFU of CVB3 with 10^8^ CFU of SE, SE*_rfal::Tn5_*, or PBS for 72 hours at 37 °C, and infectious viral recovery was measured by standard plaque assay. After 72 hours, minimal infectious CVB3 was recovered when incubated in PBS (Fig. 4B). In contrast, we recovered significantly more infectious CVB3 when incubated with wild-type SE, whereas SE*_rfaL::Tn5_* did not significantly increase infectious virus recovery compared with PBS (Fig. 4B). Therefore, these results suggest that the loss of the SE O-antigen substantially reduces the ability of SE to preserve CVB3 infectivity during prolonged incubation.

## DISCUSSION

Enteric viruses, such as CVB3, are easily transmitted through the fecal-oral route and initiate infection in the gastrointestinal tract, where they encounter a diverse community of intestinal bacteria. Numerous studies have demonstrated that intestinal bacteria can promote the replication, transmission, and pathogenesis of several enteric viruses, and bacterial cell wall components can enhance viral stability and infectivity (12-18, 21, 22). Previous work has also shown direct binding interactions between enteric viruses and bacteria (17-22). However, the mechanisms and characteristics of these virus-bacteria binding interactions remain poorly understood. In this study, we characterized the interactions between CVB3 and *S. enterica* serovar Enteritidis to better understand the nature of enteric virus binding to bacteria.

Our data show that LPS composition influences CVB3 binding. We observed that full-length LPS from *S. enterica* bound to CVB3, but rough-type LPS did not (Fig. 1). Additionally, LPS from *E. coli* did not bind to CVB3 (Fig. 1A and B). These findings are consistent with previous data from our laboratory showing that full-length *S. enterica* LPS enhanced CVB3 thermal stability, whereas rough-type *S. enterica* LPS from *S. enterica* and *E. coli* LPS did not (18). LPS structures and O-antigens especially are a source of structural diversity among bacterial species (26-28). One possible explanation for these differences is that CVB3 recognizes specific structural features within the *S. enterica* O-antigen that are not present in *E. coli*. The O-antigen of *S. enterica* Enteritidis features mannose, rhamnose, galactose, and importantly, tyvelose, the sugar residue that confers antigenic differences from other serotypes (29, 30). The O-antigen of *E. coli* O111, the serogroup used in this study, consists of a five-sugar moiety featuring glucose, acetylglucosamine, and colitose (31, 32). Additionally, bacteria are known to alter LPS length, branching, acetylation, and glucosylation to evade host immune responses and adapt to environmental conditions (26, 29). Therefore, it would be interesting to identify specific sugar moieties or structural elements of LPS that impact viral binding. Together, these results suggest that LPS-mediated CVB3 stabilization may depend on direct binding and is influenced by LPS composition.

Consistent with a role for O-antigen in this interaction, we confirmed that CVB3 binds directly to SE and visualized these interactions by electron microscopy (Fig. 2) Truncation of the SE O-antigen reduced CVB3 binding (Fig. 3), further suggesting that O-antigen contributes to the interaction. We next investigated whether this O-antigen-dependent binding phenotype was associated with functional effects on CVB3 infectivity and stability. We found that wild-type SE enhanced CVB3 infectivity compared to the CVB3 input, whereas SE lacking O-antigen did not (Fig. 4A). Similarly, SE significantly increased the recovery of infectious CVB3 after 72 hours, whereas incubation with SE*_rfaL::Tn5_* did not increase viral recovery (Fig. 4B). Together, these findings demonstrate that SE O-antigen contributes to CVB3 binding and is also important in SE-mediated enhancement of CVB3 infectivity and stability. The parallel effects of O-antigen truncation on viral binding, infectivity, and stability suggest that direct interactions between CVB3 and SE may underlie the ability of SE to enhance these viral properties.

Interestingly, although our results here demonstrate a correlation between CVB3 binding to SE and SE-mediated enhancement of CVB3 infectivity, other factors may influence these effects. Previous work from our laboratory shows that CVB3 can bind to *E. coli*, despite *E. coli* having no effect on CVB3 infectivity (18). These data suggest that other bacterial factors, or the specific nature of the viral-bacterial interaction, may determine whether bacterial binding results in functional effects on CVB3. Similarly, previous work on poliovirus found that there was no correlation between binding efficiency of poliovirus to a panel of bacteria and changes to the ability of poliovirus to infect cells after exposure to those bacterial species (19). However, this study detected viral infection by flow cytometry, measuring the number of infected cells, whereas assessing viral infection by plaque assay informs number of infectious virions. It is important to discern whether bacterial interactions affect infection frequency or productive infection. Identifying bacterial components that promote viral binding without enhancing infectivity or stability may help distinguish fundamentally important interactions from those that are not. Moreover, bacterial components that bind enteric viruses without enhancing infection could potentially interfere with interactions that promote viral infectivity and stability. Overall, our findings suggest that recognition of specific bacterial surface components, including distinct LPS structures, may determine whether binding leads to enhanced CVB3 infectivity and stability.

Another important direction for future studies will be to identify the site of bacterial and LPS binding on the CVB3 capsid. Previous studies with poliovirus suggest that specific regions on the viral capsid contribute to LPS binding. A single mutation in an exposed residue on the poliovirus capsid protein VP1 reduced LPS binding (16). This residue is located on the BC loop near regions involved in host-receptor binding and the hydrophobic pocket containing the “pocket factor” that contributes to capsid stability (16, 33). Similarly, differences in bacterial binding efficiency have been observed among picornaviruses with varying degrees of capsid sequence similarity (21), further suggesting that specific capsid features determine bacterial interactions. Together, these findings raise the possibility that LPS binding to specific regions of the CVB3 capsid could influence capsid conformation or dynamics, thereby affecting receptor engagement, infectivity, and stability.

In addition to the specific structures involved in CVB3 binding, physical properties of bacterial polysaccharides may influence their effects on viral stability. Previous work with poliovirus showed that short-chain GlcNAc oligomers bind poliovirus but do not enhance viral stability, whereas GlcNAc polymers longer than 20 units both bind and stabilize the virus (34). These findings further suggest that binding alone is insufficient for stabilization, and that polysaccharide length may also be an important determinant of the functional outcome of viral-bacterial interactions. It has been hypothesized that longer polysaccharides engage multiple sites on the viral surface, bridging adjacent capsid proteins to confer greater stability (34). A similar mechanism may contribute to the effects observed in our study, in which long, repeating polysaccharide chains of SE O-antigen may engage multiple sites on the CVB3 capsid to enhance viral stability. Future studies examining O-antigen chain length, in addition to O-antigen composition, will help determine which structural properties of bacterial polysaccharides are required to enhance CVB3 infectivity and stability.

An important limitation of this study is that *S. enterica* is an enteric pathogen and is not representative of the commensal bacteria that CVB3 may encounter within the intestinal microbiota. Future studies should determine whether similar interactions occur between CVB3 and commensal bacterial species and investigate how variation in O-antigen structure among these intestinal bacteria influences viral binding and subsequent effects on infection. Nevertheless, the interactions identified here provide a starting point for future work to characterize the impact of O-antigen structures from other bacterial species. Furthermore, interactions between *S. enterica* may be relevant outside the host, where enteric viruses encounter these bacteria or their bacterial components in the environment. Enteric bacterial and viral pathogens, including *Salmonella* species and Coxsackieviruses, are commonly detected in municipal wastewater systems, while enteric viruses can also persist in other environmental settings including air, soil, and food (35-39). Moreover, LPS is released from Gram-negative bacteria during growth, cell division, and lysis and is routinely detected in wastewater treatment systems, providing opportunities for enteric viruses to encounter both bacterial cells and free LPS outside of the host. (26, 40, 41). Thus, the interactions characterized in this study may have implications not only for viral-bacterial interactions in the gut, but also for viral persistence and transmission in the environment. Further investigation of these interactions across diverse bacterial species and environmental settings may provide a more complete understanding of the factors that influence enteric viral transmission and identify strategies towards limiting transmission.

In conclusion, our data demonstrate that the O-antigen of *S. enterica* LPS is an important determinant of CVB3 binding and contributes to bacteria-mediated enhancement of CVB3 infectivity and stability. These results highlight the importance of specific bacterial structures in determining the functional consequences of enteric viral-bacterial interactions and provide a foundation for investigating interactions between CVB3 and other bacterial species and cell wall components. Future studies defining the bacterial structures and viral capsid regions involved in these interactions will further our understanding of the molecular mechanisms underlying bacteria-mediated enhancement of enteric viruses. Moreover, examining these interactions in the context of environmental transmission may inform approaches to sanitation, disinfection, and wastewater treatment aimed at limiting enteric virus persistence and spread. Ultimately, a better understanding of the molecular and environmental factors governing enteric viral-bacterial interactions may reveal new opportunities to disrupt these interactions for the development of novel therapies designed to reduce viral infection and transmission.

## MATERIALS AND METHODS

### Cells and virus

HeLa cells were grown in Dulbecco’s modified Eagle’s medium (DMEM) supplemented with 10% calf serum, 1% penicillin-streptomycin, and 1% amphotericin B at 37°C with 5% CO_2_. Vero E6 cells were grown in DMEM supplemented with 10% fetal bovine serum, 1% penicillin-streptomycin, and 1% amphotericin B at 37°C with 5% CO_2_. CVB3-Nancy stocks were prepared as described previously (42). CVB3 was quantified by standard plaque assays using HeLa or Vero E6 cells as previously described (16).

### Bacteria and lipopolysaccharide

*Salmonella enterica* serovar Enteritidis and transposon mutant *S.* Enteritidis *rfaL::Tn5* stocks were kindly provided and generated by Basel Abuaita (Louisiana State University) (24). Bacteria were grown in LB media or LB media with kanamycin at 50 μg/mL in a 4-mL culture incubated at 37°C for 16 hours with agitation at 220 rpm. CFU per milliliter was quantified by standardizing absorbance measurements at optical density at 600 nm with CFU on appropriate agar plates. Before use in experiments, bacterial cultures were pelleted at 3,500 rpm for 30 minutes, washed with PBS, and pelleted again. Bacterial pellets were homogenized in PBS or serum-free DMEM. LPS from *Salmonella enterica* serotype Enteritidis and *Salmonella enterica* serotype Minnesota Re 595 were obtained from Sigma-Aldrich. Biotinylated LPS molecules from *E. coli* O111:B4 were obtained from InvivoGen.

### LPS binding assay

LPS from *S. enterica* serotype enteritidis was labeled with EZ-link^TM^ biotin-LC-hydrazide (Thermo Scientific) as previously described (43). The biotinylated LPS was quantified using a total carbohydrate assay kit (Sigma-Aldrich) with unlabeled commercial *S. enterica* serotype enteritidis LPS used for the standard curve. 10^8^ PFU of CVB3 was incubated with 50 μg of biotinylated LPS from *S. enterica* serotype enteritidis or *E. coli* O111:B4 for 1 hour at 37°C. The mixture was then added to a monomeric avidin column (Thermo Scientific) and fractions were collected as described previously and quantified by standard plaque assays (12). For competition assays, equal amounts of biotinylated LPS and unlabeled LPS from *S. enterica* serotype enteritidis or *Salmonella enterica* serotype Minnesota Re 595 were incubated with CVB3 and binding was assessed using the monomeric avidin column described previously.

### Virus-bacteria pulldown binding assay

10^5^ PFU of CVB3 was incubated with 10^7^, 10^8^, or 10^9^ CFU of bacteria or ∼3.5 x 10^6^ inert beads (Dynabeads M-280 streptavidin; Invitrogen) in serum-free DMEM for 1 hour at 37°C to facilitate binding. For binding assays comparing wildtype *S.* Enteritidis and *S.* Enteritidis *rfaL::Tn5*, 10^9^ CFU were used. For binding kinetic assays, individual incubations were set up for processing at 15, 30, 45, and 60 minutes. Following incubation, samples were centrifuged at 5,000 relative centrifugal force (rcf) for 10 minutes and the bacterial pellets were washed with PBS. Samples were resuspended in PBS, and 1/10 volume of chloroform was added to the samples and centrifuged at 13,000 rcf for 5 minutes to collect bound virus in the supernatant. Bound virus was quantified by standard plaque assay or by quantitative reverse transcription PCR.

### Electron Microscopy

CVB3 was harvested from cell lysate and supernatant, filtered using a 0.2 μm filter, and viral pellets were recovered by ultracentrifugation and treated with MgCl_2_, DNase, RNase, trypsin, EDTA, and n-lauryl sarcosine for enhanced viral particle stability and degradation of extraneous cellular contaminants. Virus particles were collected by potassium-tartrate gradient purification and concentrated. Purified and concentrated virus bound to bacteria was imaged by negative stain electron microscopy at the Center for Electron Microscopy at Indiana University School of Medicine. Negative stained grids were prepared by dropping 3 µl of sample onto a 200-mesh nickel grid (EM Sciences). The excess sample was removed by touching the edge of the grid against P4 filter paper (Fisher Scientific). The grid was then placed sample side down onto a 40 µl drop of UranyLess (EM Sciences) for one minute. The excess stain was blotted away with filter paper. The grids were dried in a vacuum desiccator (SP BelArt) for 1 hour before imaging. Micrographs were collected on a Tecnai Spirit BioTwin transmission electron microscope (FEI) operated at 80 kV with an AMT NanoSprint 6 CMOS camera (AMT).

### Viral infectivity and stability assays

For viral infectivity assays, 10^5^ PFU of CVB3 was incubated with 10^8^ CFU of bacteria or PBS for 6 hours at 37°C. Following incubation, 1/10 volume of chloroform was added to the samples as described before. Infectious virus was quantified by standard plaque assay and compared titers to 10^5^ PFU in PBS preincubation. For viral stability assays, 10^5^ PFU of CVB3 was incubated with 10^8^ CFU of bacteria or PBS for 72 hours at 37°C. As described before, infectious virus was recovered by chloroform extraction, quantified by standard plaque assay, and compared to an input control.

### Statistical analysis

Statistical analyses were performed using GraphPad Prism version 11. Comparisons between control and experimental groups were analyzed using a one-way analysis of variance (ANOVA) with multiple comparisons. For LPS binding assays, area under the curve was determined using GraphPad Prism.

## ACKNOWLEDGEMENTS

We thank the Center for Electron Microscopy at Indiana University School of Medicine for performing the negative stain electron microscopy imaging.

This work is funded by F31 AI194703 and R01 AI165611.

